# Circulation, transmission, and West Nile virus interference of insect-specific viruses in *Culex pipiens in vivo*

**DOI:** 10.64898/2026.12.11.773426

**Authors:** Tom van der Most, Wessel Willemsen, Michelle Schinkel, Megan A Wallace, Charlotte Linthout, Rody Blom, Louie Krol, Bas B Oude Munnink, Reina S. Sikkema, Maarten Schrama, Sander Koenraadt, Jelke J. Fros, Pascal Miesen, Gorben P. Pijlman, Ronald P. van Rij

## Abstract

Mosquitoes harbor both arboviruses, which cycle between mosquito and vertebrate hosts, and insect-specific viruses (ISVs), which are transmitted directly between mosquitoes. Some ISVs have been suggested to influence the vector competence of mosquitoes for arboviruses. However, for most geographic regions it is unknown which ISVs are prevalent, how they are maintained in mosquito populations, and whether their presence impacts arbovirus transmission. Here, we isolated two ISVs, alphamesonivirus 1 (AMV1) and a virus from a subclade of the proposed Negev virus taxon (NEGV), from *Culex pipiens* mosquitoes in the Netherlands and found that both viruses were widespread across the country. AMV1 established a productive infection in a laboratory colony derived from local *Cx. pipiens* upon ingestion of a virus-spiked sugar meal and was expectorated in the saliva. Despite reaching high viral titers after both oral and intrathoracic inoculation, we found no evidence of vertical transmission of AMV1, suggesting that horizontal transmission through saliva may contribute to AMV1 maintenance in nature. NEGV was not vertically transmitted after intrathoracic injection, and both oral infection and viral expectoration in saliva were limited, leaving its transmission routes to be elucidated. We investigated the impact of these ISVs on the vector competence of *Cx. pipiens* for a local strain of West Nile virus (WNV). Intrathoracic injection of NEGV, but not AMV1, significantly reduced the WNV infection rate, but did not affect viral load in infected individuals. Our results suggest that widespread NEGV circulation may affect WNV transmission dynamics by *Cx. pipiens* mosquitoes.

**Importance:** Mosquitoes carry many viruses besides those that cause disease in humans and animals. These insect-specific viruses may influence how efficient mosquitoes transmit pathogens such as West Nile virus. However, little is known about which insect-specific viruses are common in natural mosquito populations, how they spread, and whether they affect disease transmission. We identified two widespread insect-specific viruses in *Culex pipiens*, the main WNV vector in northwestern Europe, and investigated which transmission routes may allow them to persist in mosquito populations. Our results suggest that one of these viruses, alphamesonivirus 1, may be transmitted through saliva, representing an underappreciated mechanism of maintenance in nature. In addition, we found that the other virus, Negev virus, reduced the likelihood that mosquitoes became infected with WNV. These findings improve our understanding of the mosquito virome and show that naturally occurring mosquito viruses may influence the transmission of important mosquito-borne diseases.

## Introduction

Arboviruses (*<u>ar</u>*thropod-*<u>bo</u>*rne viruses) are transmitted between vertebrates by blood-feeding arthropods such as mosquitoes and ticks. Mosquitoes are vectors for arboviruses with substantial medical and economic impact, including dengue, chikungunya and West Nile virus (WNV) *(Gould et al., 2025; Zheng et al., 2025)*. The mosquito midgut is exposed to arboviruses with the ingestion of blood from viremic vertebrates. Onward transmission requires arbovirus replication in midgut cells, followed by dissemination into the hemocoel and infection of the salivary glands, after which the virus is expectorated with the saliva into a new vertebrate host during a subsequent blood meal. The geographical distribution of arboviruses has been expanding, in part driven by climate change and increased human mobility and trade *(de Souza & Weaver, 2024)*. Over the past two decades, WNV has become increasingly widespread across Europe *(Heinrich et al., 2026; Young et al., 2021)*, where it is primarily transmitted by *Culex* mosquitoes, with *Culex pipiens* considered the principal vector *(European Centre for Disease Prevention and Control & European Food Safety Authority, 2023; Nistor et al., 2026; Vogels et al., 2017)*. WNV was for the first time found in the Netherlands in 2020, when a localized outbreak was identified through detections in *Cx. pipiens* mosquitoes and birds *(Sikkema et al., 2020)* and subsequently in eight symptomatic human cases *(van Ewijk et al., 2024)*. In 2026, a substantially larger outbreak occurred, with 77 human cases and twelve deaths recorded as of the 5^th^ of November *(Rijksinstituut voor Volksgezondheid en Milieu, 2026)*. The record-high numbers of human WNV cases and animal outbreaks across the European Union in 2026 *(European Centre for Disease Prevention and Control, 2026)* underscore the relevance of studying the factors shaping the vector competence of *Cx. pipiens* for WNV.

Besides occasional arbovirus infection, mosquitoes are often persistently infected with a large diversity of insect-specific viruses (ISVs) that are not transmitted to vertebrates *(Atoni et al., 2019)*. It has been suggested that ISVs are primarily maintained in mosquito populations through vertical transmission from parents to offspring *(Altinli et al., 2021; Elrefaey et al., 2020; Öhlund et al., 2019; Patterson et al., 2020)*. Indeed, multiple insect-specific flaviviruses such as cell-fusing agent virus, Culex flavivirus, and Aedes flavivirus were shown to be effectively transmitted vertically *(Bolling et al., 2012; Logan et al., 2022; Peinado et al., 2022; Saiyasombat et al., 2011)*, although venereal transmission has also been observed *(Logan et al., 2022; Peinado et al., 2022)*. However, other transmission routes may also occur. For example, mosquito densoviruses have been found to be transmitted to larvae through the release of viruses in water bodies, alongside vertical and venereal transmission *(Johnson & Rasgon, 2018; Werling et al., 2022)*. However, transmission routes have only been investigated for a limited number of ISV taxa, leaving it largely unclear how ISVs persist in mosquito populations *(Cross et al., 2020; Heinig-Hartberger et al., 2023; Jagtap et al., 2023; Joseph et al., 2023; Ye et al., 2020)*. Studying the transmission routes of other ISV taxa will improve our understanding of viral ecology and may facilitate the development of representative *in vivo* infection models to investigate their impact on arbovirus vector competence.

Several studies have reported that specific ISVs affect arbovirus replication and transmission *(Baidaliuk et al., 2019; Goenaga et al., 2015; Hall-Mendelin et al., 2016; Nasar et al., 2015; Olmo et al., 2023; Romo et al., 2018)*, although the underlying mechanisms are largely unexplored *(de Faria et al., 2024)*. A pre-existing ISV infection may impede arbovirus infection in key tissues such as the midgut and salivary glands by competing for the same receptors or host resources or, conversely, facilitate arbovirus infection by creating a favorable intracellular environment. Alternatively, ISVs may indirectly interact with arboviruses by priming or interfering with mosquito antiviral immune responses. ISV-arbovirus interactions have often been studied through co-infection or superinfection experiments in cell lines, which are practical, easy to manipulate, and provide valuable insights into potential cellular interactions and mechanisms *(Agboli et al., 2019)*. However, commonly used embryonic or larval cell lines may not represent naturally infected mosquito tissues, and ISVs and arboviruses may differ in their tissue tropisms within mosquitoes. *In vivo* arbovirus interactions have been studied for only a limited number of taxa, including flaviviruses, alphaviruses, a phasivirus and a mesonivirus *(Baidaliuk et al., 2019; Goenaga et al., 2015; Hall-Mendelin et al., 2016; Kent et al., 2010; Koh et al., 2021; Nasar et al., 2015; Olmo et al., 2023; Romo et al., 2018; Talavera et al., 2018; Ye et al., 2020)*. However, the relevance of such interactions to natural virus ecology remains unclear as long as it is unknown whether the investigated ISV is a prevalent or widespread member of the virus community of the mosquito vector under study. Increased understanding of naturally occurring ISV-arbovirus interactions may aid our ability to predict the dynamics of arbovirus outbreaks and inform novel intervention strategies.

Here, we isolated two ISVs, alphamesonivirus 1 (AMV1) and a virus from a subclade of the proposed Negev virus (NEGV) taxon, from *Cx. pipiens* mosquitoes in the Netherlands and found that both viruses were widespread across the country. To characterize these viruses *in vivo*, we established infection models using intrathoracic injection and oral inoculation with a virus-spiked sugar solution in a laboratory colony of *Cx. pipiens* from the Netherlands. As the transmission routes of these viral taxa *(Mesoniviridae* and negevirus) are mostly unexplored, we used these models to study vertical transmission and viral expectoration in saliva. Finally, to explore whether the natural presence of these ISVs may influence WNV transmission by *Cx. pipiens*, we assessed whether prior infection with either ISV affected infection with a Dutch WNV isolate.

## Results

### Isolation of a negevirus and a mesonivirus from *Culex pipiens* in the Netherlands

To isolate ISVs from *Cx. pipiens* mosquitoes in the Netherlands, we cultured filtered homogenate from each of nine mosquito pools on *Aedes albopictus* C6/36 cells, which are deficient in the antiviral RNA interference response *(Brackney et al., 2010)* and highly sensitive to virus infection *(Figure 1A)*. Three pools contained female *Cx. pipiens* mosquitoes caught in a nature area on the Haarzuilens estate, north-west of the city of Utrecht *(Supplemental table 1)* in the late summer of 2020. These pools had tested positive for WNV with RT-PCR *(Sikkema et al., 2020)*, although efforts to isolate WNV from these pools on African green monkey Vero, *Cx. quinquefasciatus* HSU, *Cx. tarsalis* CT and C6/36 cells had been unsuccessful. Six additional pools contained mosquitoes that were trapped earlier in the summer of 2020 in an urban area in the city of Wageningen *(Supplemental table 1)*. Mosquito homogenates were passaged on C6/36 cells and consistent cytopathic effect (CPE) was observed for five out of these nine mosquito pools *(Supplemental figure 1)*. Nanopore sequencing on culture medium from the final passage identified three RNA viruses *(Table 1)*, the presence of which was confirmed with RT-PCR on residual mosquito homogenates from both locations *(Supplemental figure 2)*.

**Figure 1:**
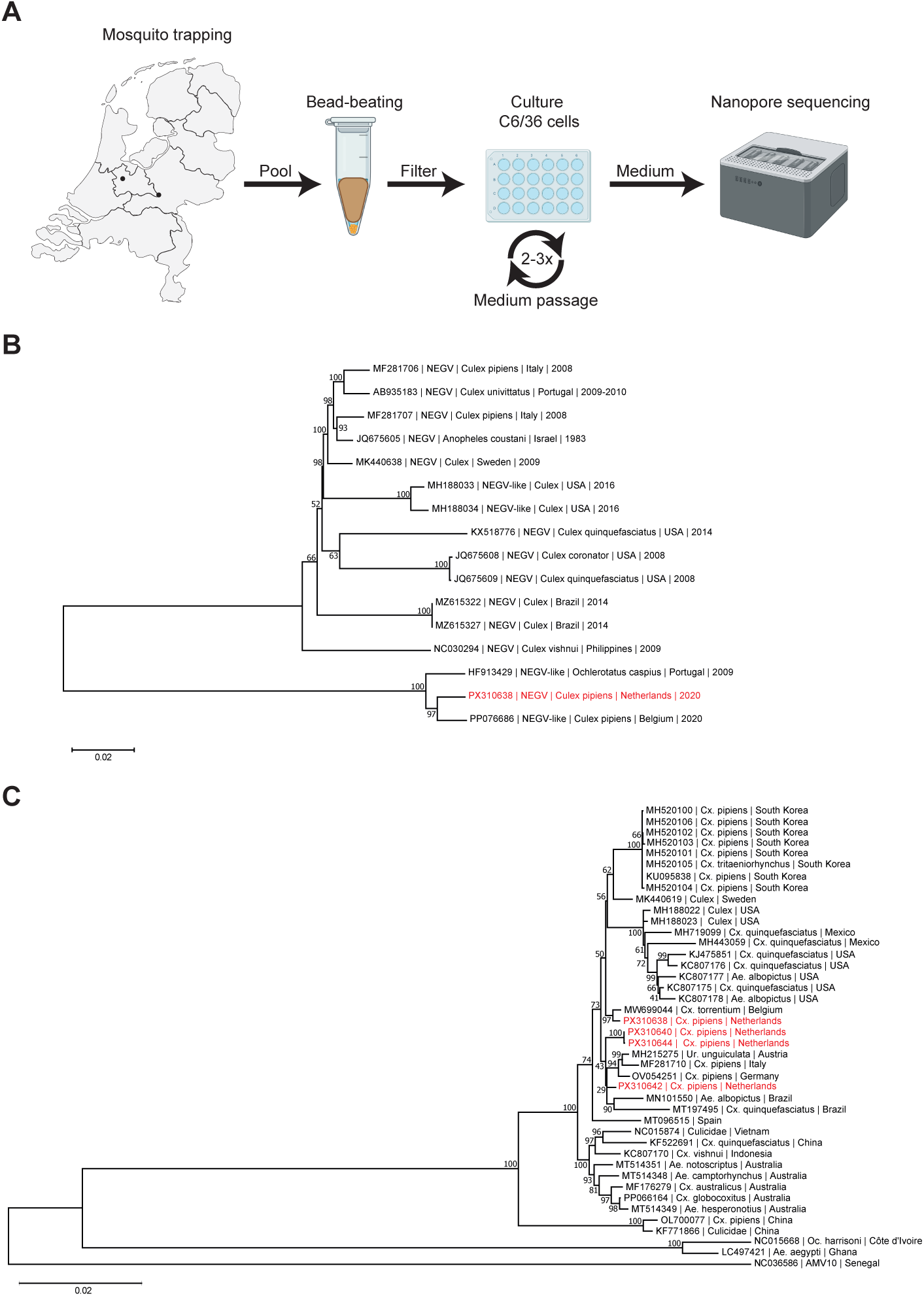
Isolation of a negevirus and a mesonivirus from Culex pipiens in the Netherlands. A) Overview of the study design for isolating viruses from pools of *Cx. pipiens* from two locations in the Netherlands. B) Maximum likelihood tree of the ORF1 nucleotide sequence of selected negeviruses. C) Maximum likelihood tree of the ORF1a nucleotide sequence of all AMV1 sequences with the AMV10 reference sequence as an outgroup. For B–C, numbers indicate bootstrap support values for the associated nodes based on 500 repetitions, and the scalebars indicate the number of substitutions per site for the branch lengths. Sequences identified in this article are highlighted in red.

**Table 1:** Overview of Nanopore sequencing results.

| **Mosquito pool** | **Sampling location** | **Virus isolate** | **Virus name** | **Genbank acc. nr.** | **Recovered genome size (%)\*** | **Closest match** | **Nucleotide identity** |
|---|---|---|---|---|---|---|---|
| HZ1 | Haarzuilens, Utrecht | AMV1_HZ1 | Alphamesonivirus 1 | PX310641 | 19775 bp (98%) | Alphamesonivirus cavallyense (MW699044) | 99.69% Nt |
|  |  | NEGV_HZ1 | Negev virus | PX310638 | 9330 bp (98%) | Negev-like virus 174 (PP076686) | 98.19% Nt |
| HZ3 | Haarzuilens, Utrecht | NEGV_HZ3 | Negev virus | PX310639 | 8703 bp (91%) | Negev-like virus 174 (PP076686) | 98.20% Nt |
|  |  | UMAV_HZ3 | Umatilla virus | N/A | <150 bp (N.A.) | N.A. | N.A. |
| WG3 | Wageningen | AMV1_WG3 | Alphamesonivirus 1 | PX310642 | 19593 bp (97%) | Alphamesonivirus cavallyense (OV054251) | 99.57% Nt |
| WG5 | Wageningen | AMV1_WG5 | Alphamesonivirus 1 | PX310643 | 19751 bp (98%) | Alphamesonivirus cavallyense (OV054251) | 99.55% Nt |
|  |  | NEGV_WG5 | Negev virus | PX310640 | 6124 bp (64%) | Negev-like virus 174 (PP076686) | 98.17% Nt |
|  |  | UMAV_WG5 | Umatilla virus | N/A<sup>‡</sup> | 3538 bp (90%)<sup>†</sup> | Umatilla virus (OV055169) | 97.34% Nt<sup>†</sup> |
| WG6 | Wageningen | AMV1_WG6 | Alphamesonivirus 1 | PX310644 | 19580 bp (97%) | Alphamesonivirus cavallyense (OV054251) | 99.54% Nt |

\*Percentage of reference sequences: AMV1 (NC015874), NEGV (NC030294), UMAV (segment 1: NC024503)
† Recovered genome size and nucleotide identity of segment 1
‡ The complete genome sequence and corresponding Genbank accession numbers of this virus isolate are reported elsewhere.

Three large contigs (6124–9330 bp; GenBank accession numbers: PX310638–PX310640) related to the unclassified taxon *Negevirus* were obtained from the passaged media of three mosquito pools, originating from both locations *(Table 1)*. Negeviruses are enveloped, positive-sense, single-stranded RNA viruses, identified across the world in many mosquito species and some other insects (e.g. phlebotomine sand flies) *(Auguste et al., 2014; Carapeta et al., 2015; da Paz et al., 2024; da Silva Ribeiro et al., 2022; Fujita et al., 2017; Kallies et al., 2014; Kawakami et al., 2016; Lu et al., 2020; Nabeshima et al., 2014; Nunes et al., 2017; O’Brien et al., 2017; Suvanto et al., 2020; Vasilakis et al., 2013; Wang et al., 2019)*. Related negev-like viruses have been discovered in a wider range of insects *(He et al., 2023; Lu et al., 2024; Quito-Avila et al., 2024; Schoonvaere et al., 2018; Silva et al., 2024; Zhang et al., 2022)*. Alignments of the overlapping regions of the three contigs (6124–8703 bp) indicated the presence of three mostly identical (99.64–99.74% nt identity) viruses. The sequences fully aligned with high nucleotide identity (97–98%) to two previously reported viral sequences tentatively named ‘Negev-like virus #174’, which were identified in a single *Cx. pipiens pipiens* mosquito from Belgium (PP076686) *(De Coninck et al., 2024)* and a pool of *Aedes (Ochlerotatus) caspius* mosquitoes from Portugal (HF913429) *(Carapeta et al., 2015; Ferreira et al., 2013)*. Partial viral genome sequences (10–25% coverage) from *Cx. pipiens* in France (OP264879) and *Ae. caspius*, *Cx. pipiens* and *Culex theileri* (LC011533–LC011540) also shared high similarity (97% nt). The largest contig represented the near full-length genome of the negevirus, containing the complete coding sequence for all three major open-reading frames (ORF). ORF1 (2368 aa) contained a viral methyltransferase domain (aa 169–462; PFAM: PF01660), a FtsJ-like methyltransferase (aa 837–1024; PFAM: PF01728), a viral superfamily I RNA helicase domain (aa 1395–1656; PFAM: PF01443) and the RNA-dependent RNA polymerase (aa 1908–2327; PFAM: PF00978), as reported previously *(Carapeta et al., 2015)*. ORF2 (400 aa) and ORF3 (208 aa) encode a predicted glycoprotein (aa 61–344; PFAM: PF16506) and an SP24 membrane protein (aa 51–189; PFAM: PF16504), respectively. The genome organization of our negevirus isolate is comparable to other negeviruses *(Nunes et al., 2017; Vasilakis et al., 2013)* and protein lengths are identical to sequences of the exemplar NEGV *(Vasilakis et al., 2013)*. Phylogenetic analysis of ORF1 (representing ∼75% of the genome) identified two monophyletic clusters (bootstrap = 100): one comprising our negevirus isolate and the two Negev-like #174 sequences (> 98% nt and > 99% aa identity between sequences within the cluster), and one containing all other NEGV sequences and several sequences denoted as Negev-like (> 93% nt, > 95% aa identity between sequences within the cluster) *(Figure 1B)*. Notably, ORF1 sequence identities between the sequences of both clusters were relatively high (> 86 % nt, > 95% aa identity), compared with those between ORF1 sequences (full-length or concatenated methyltransferase-helicase-RdRP domains) of negeviruses proposed to represent different species (< 71% nt, < 80% aa) *(Nunes et al., 2017; Vasilakis et al., 2013)*. As demarcation criteria for negeviruses have not been formalized, we will tentatively refer to our negevirus as NEGV, forming a more deviant subcluster of viruses with the sequence from Belgium and one of the sequences from Portugal.

Additionally, four near full-length sequences (19,580–19,775 bp; Genbank accession numbers: PX310641–PX310644) related to alphamesonivirus 1 (AMV1, species *Alphamesonivirus cavallyense;* genome size ∼20200 bp) were obtained from four mosquito pools, originating from both locations *(Table 1)*. AMV1 is a member of the *Mesoniviridae* (order *Nidovirales*), a recently established family of enveloped, positive-sense RNA viruses with large genomes *(Lauber et al., 2012; Nga et al., 2011; Zirkel et al., 2011)*, which have been detected in a wide range of mosquito species across the world *(Diagne et al., 2020; Kuwata et al., 2013; Vasilakis et al., 2014; Wang et al., 2017; Warrilow et al., 2014; Zirkel et al., 2013)*. Full-genome alignment (across 19,301 bp) indicated that the four isolates were highly similar to each other (99.59–99.99% nt) and to viral sequences obtained from *Cx. torrentium* in Belgium (MW699044; > 99.5% nt) and *Cx. pipiens* in Germany (OV054251; > 99.5% nt). Notably, high sequence conservation was observed across all 39 available AMV1 genome sequences (including the four sequences generated in this study), originating from Europe, North America, South America, Asia and Oceania. These genomes were obtained from mosquitoes collected between 1981 and 2020 and exhibited > 97% nt identity despite being associated with seven species within the *Culex* genus, four species within the *Aedes* genus, and *Uranotaenia unguiculata*. Greater sequence divergence was observed for two AMV1 sequences from the African continent, which shared approximately 91% nt identity with the other genomes. These sequences were obtained from *Aedes aegypti* in Ghana (LC497421) and *Aedes (Ochlerotatus) harrisoni* from Côte d’Ivoire (NC015668). A maximum likelihood tree of the nucleotide sequence of the ORF1a polyprotein (2495–2504 aa) showed a monophyletic clade of all sequences derived outside of Africa (bootstrap = 100), with approximate subclustering by geographical origin, but no apparent clustering by host mosquito species or genus *(Figure 1C)*.

Apart from NEGV and AMV1, sequences of the arbovirus Umatilla virus (UMAV; species *Orbivirus umatillaense*) were detected in two pools, originating from both locations *(Table 1)*. UMAV is an orbivirus (family *Reoviridae*) with a genome comprising ten dsRNA segments encoding twelve proteins (VP1–VP7, NS1–NS5). The complete genome sequence and detailed characterization of one of the Umatilla virus isolates are described elsewhere *(van der Most et al., manuscript under review)*.

### NEGV and AMV1 are prevalent and widely distributed

To study the prevalence and distribution of NEGV and AMV1 in the Netherlands, we tested 132 pools of *Cx. pipiens* mosquitoes caught in the summer of 2020 at 15 locations for the presence of NEGV and AMV1 *(Figure 2A, Supplemental table 2)*. PCR primers were designed to amplify all known sequences belonging to AMV1 or NEGV, but not other alphamesonivirus species or a selection of proposed negevirus species *(see M&M)*. Both NEGV and AMV1 were prevalent and widely distributed across the Netherlands. NEGV was detected in 53 mosquito pools (Minimum infectious ratio [MIR] = 45.07 per 1000 mosquitoes) and AMV1 in 39 pools (MIR = 33.16 per 1000 mosquitoes), with each virus detected in 12 of the 15 locations *(Figure 2BC)*. The estimated overall prevalence was 5.7% (2-log likelihood bounds 4.3–7.4) for NEGV and 3.9% (2-log likelihood bounds 2.8–5.2) for AMV1, although it varied considerably between locations *(Supplemental figure 3)*.

**Figure 2:**
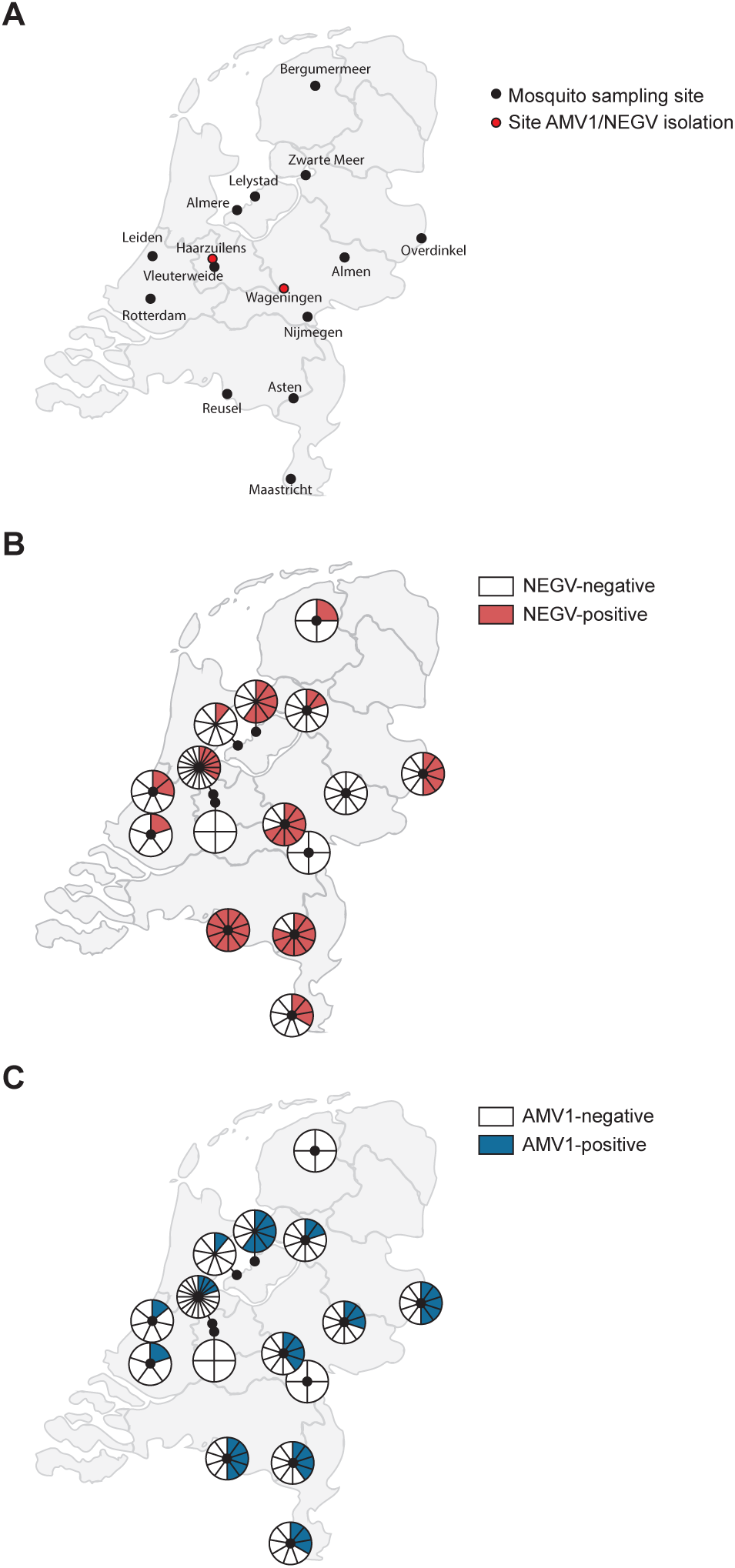
NEGV and AMV1 are prevalent and widely distributed in *Culex pipiens* across the Netherlands in 2020. A) Mosquito sampling sites across the Netherlands, highlighting in red the two locations from which AMV1 and NEGV were isolated. B–C) Pie charts indicating the number of *Cx. pipiens* pools that are RT-PCR positive for either NEGV (red, in B) or AMV1 (blue, in C) at the indicated mosquito sampling sites. Each slice represents one mosquito pool of 1–10 mosquitoes.

### Infectious AMV1 particles are expectorated with the saliva

To characterize AMV1 and NEGV infection in a relevant mosquito model, we inoculated male and female *Cx. pipiens* (biotype *pipiens*) with either virus by intrathoracic injection. All NEGV-inoculated females became infected (24/24), with median virus titers peaking at day 3 post-injection at 1 x 10^7^ 50% tissue culture infectious dose (TCID_50_) per mosquito (95% confidence interval (CI) 3.16 x 10^6^–3.16 x 10^7^) and declining to 2.08 x 10^5^ at day 14 (95% CI 3.16 x 10^4^–3.16 x 10^5^; Mann-Whitney U, *p* = 0.0022; *Figure 3A)*. Similarly, all but one female mosquito became infected with AMV1 after inoculation (22/23), with stable median viral titers between 3.16 x 10^9^ and 6.58 x 10^9^ TCID_50_ per mosquito (range 1 x 10^9^–3.16 x 10^10^) over 14 days *(Figure 3A)*. Virus infection did not significantly affect mortality in either male or female *Cx. pipiens* as compared to their respective PBS-injected controls *(Figure 3B;* Log-Rank females *p =* 0.3419; males *p* = 0.3894). Notably, males appeared to be more sensitive to the injection procedure than females (Log-Rank for comparison PBS injected and CO_2_ sedated mosquitoes *p* = 0.3613 for females; *p* = 0.0013 for males), with deaths occurring primarily in the first 3 days following the procedure *(Figure 3B)*.

**Figure 3:**
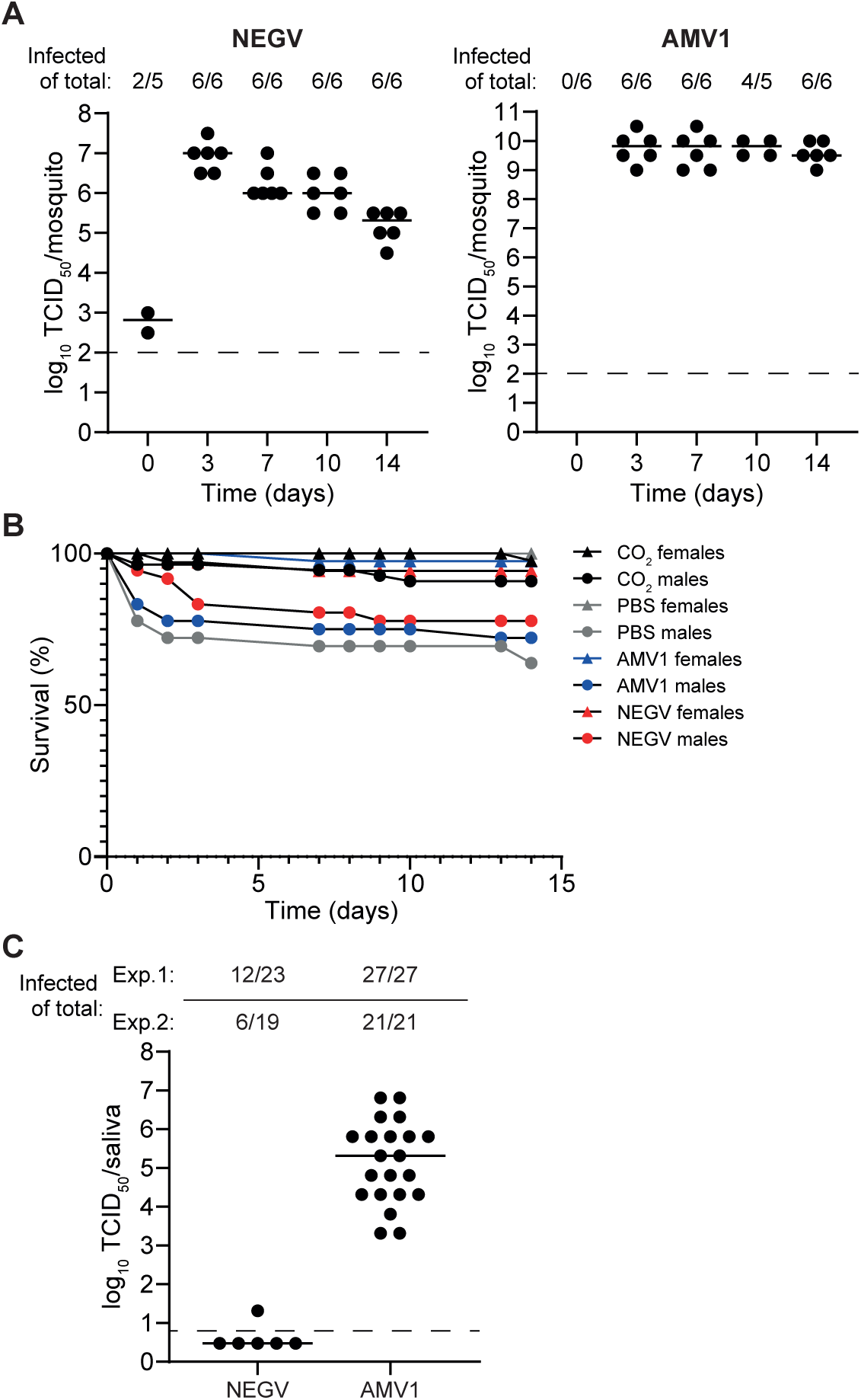
Infectious AMV1 particles are expectorated in the saliva of *Culex pipiens*. A) Time course of the viral load in female *Cx. pipiens* after intrathoracic inoculation with either NEGV (left panel) or AMV1 (right panel). The proportion of infected mosquitoes per time point is indicated above the charts. B) Survival curves of male and female *Cx. pipiens* following only sedation (CO_2_) or after intrathoracic inoculation with PBS, AMV1 or NEGV. Each group consisted of 35–55 mosquitoes. C) Presence and quantity of infectious virus particles in the saliva of female *Cx. pipiens* at 14 days after virus infection. Proportion of CPE-positive saliva for two independent experiments is given above the chart. Virus titers in saliva were quantified in the second experiment. In A and C, symbols indicate viral titers in individual mosquitoes, and the median is indicated with a horizontal line. The dashed line indicates the TCID_50_ calculation limit.

Interestingly, infectious virus particles were detected in the saliva of female *Cx. pipiens* for both viruses at 14 days post-infection *(Figure 3C)*. In AMV1-infected mosquitoes, all tested saliva samples contained infectious AMV1 particles (100%, 95% CI 93–100) with a median titer of 2.06 x 10^5^ TCID_50_ (95% CI 2.06 x 10^4^ – 6.5 x 10^5^; *Figure 3C*). In contrast, infectious NEGV particles were detected in only 43% of saliva samples (95% CI 29–58), and only a single sample yielded a virus titer above the limit of calculation (> 6.5 TCID_50_/saliva sample; *see M&M; Figure 3C*). Notably, it is possible that NEGV titers in the saliva would have been higher if evaluated prior to day 14 post-injection, as body titers already peaked at day 3 *(Figure 3A)*. In conclusion, intrathoracic injection of AMV1 and NEGV resulted in efficient infection of *Cx. pipiens* females, with nearly all mosquitoes infected, high viral titers, and viral persistence for at least 14 days. AMV1 was additionally found to be effectively expectorated, as infectious particles were detected in all saliva samples across two replicate experiments at relatively high titers.

### NEGV and AMV1 infection of *Culex pipiens* through oral inoculation

Based on the detection of infectious AMV1 particles in the saliva, we hypothesized that the virus could be deposited onto nectar sources and horizontally transmitted to mosquitoes through co-feeding or subsequent feeding on the same source. We therefore tested whether a single oral exposure to a sugar solution spiked with AMV1 or NEGV could establish infection of *Cx. pipiens*. For NEGV, viral RNA levels exceeding input levels were observed in 33% of females (95% CI 16–56) and 71% of males (95% CI 35– 94) at 14 days post-inoculation *(Figure 4A)*, indicating viral replication in a subset of individuals. Similar proportions were observed for NEGV titers at 5 days post-inoculation (females 47%, 95% CI 25–70; males 71%, 95% CI 45–88), with NEGV titers decreasing over time until day 14 *(Figure 4B)*, as was also observed after intrathoracic inoculation *(Figure 3A)*. For AMV1, nearly all female and male mosquitoes showed increased RNA levels relative to the input at 14 days post-inoculation (females 89%, 95% CI 67–98; males 100%, 95% CI 51–100; *Figure 4A*). Similarly, infectious virus was detected in 89% of females (95% CI 57–99) and 100% of males, 95% CI 51–100), reaching median viral titers of 6.58 x 10^8^ TCID_50_ per mosquito *(Figure 4C)*.

**Figure 4:**
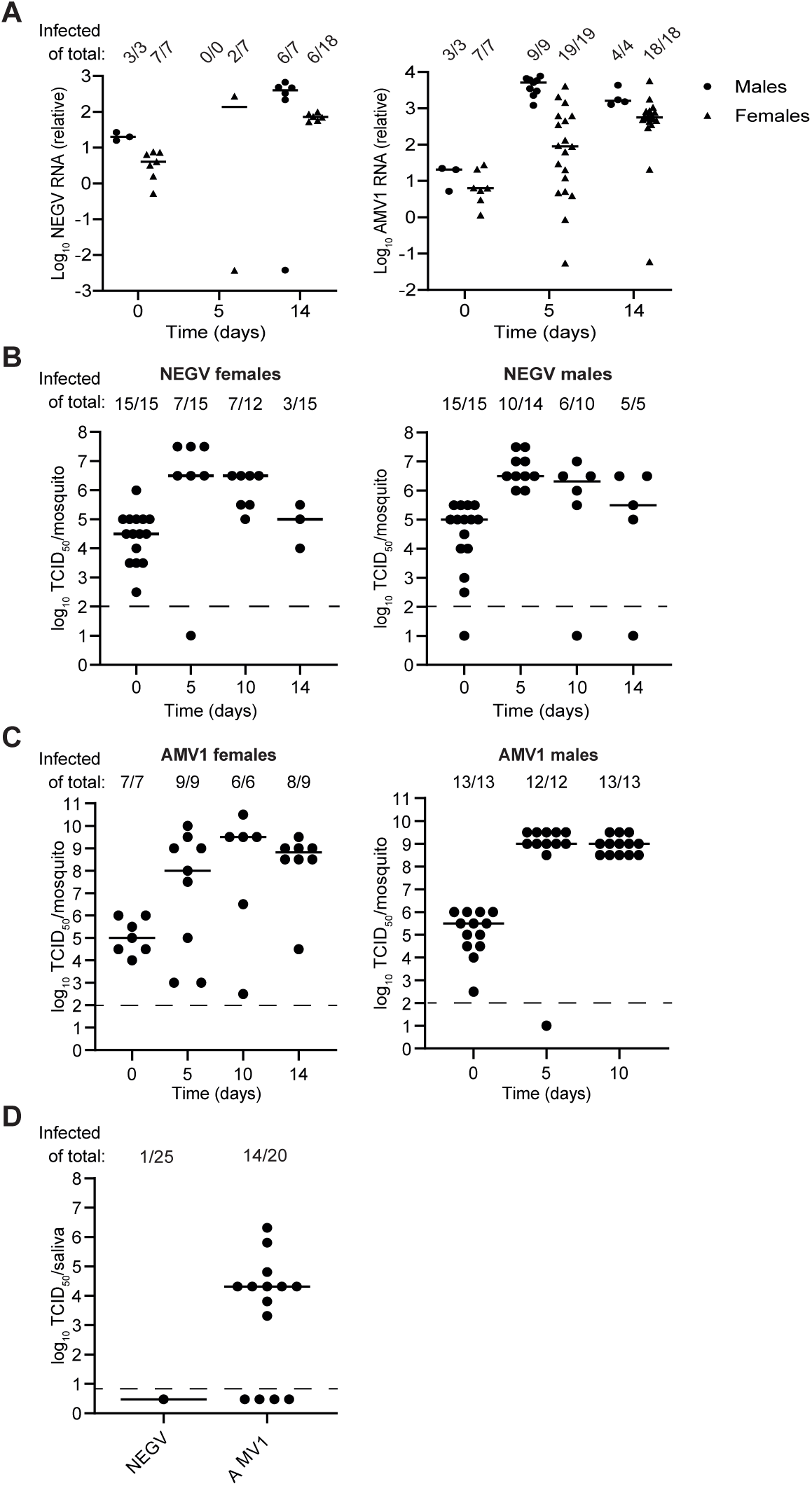
Oral infection of *Culex pipiens* with NEGV and AMV1. A–C) Virus load following oral inoculation of NEGV or AMV1 in *Cx. pipiens* through a virus-spiked sugar meal. In two independent experiments either A) viral RNA or B–C) virus titers were quantified over time in both females and males. D) Virus titers in the saliva of female mosquitoes at 14 days after oral inoculation. Symbols in panel A indicate the sex of the mosquitoes. Numbers above the charts indicate the proportion of A) PCR-positive or B–D) CPE-positive mosquitoes. A–D) Symbols indicate data from individual mosquitoes, and horizontal lines indicate the median. The dashed line in B–D indicates the TCID_50_ calculation limit.

To determine whether orally infected mosquitoes also expectorate virus with the saliva, viral titers in the saliva were quantified at 14 days post-inoculation. Only one saliva sample from NEGV-inoculated mosquitoes was found to contain infectious virus *(Figure 4D),* in line with the low number of infected mosquitoes at this time point *(Figure 4B)*. In contrast, AMV1 was present in 70% (95% CI 48–85) of saliva samples from orally inoculated mosquitoes with a median titer of 2.06 x 10^4^ TCID_50_ (95% CI: below TCID_50_ calculation limit – 6.5 x 10^4^) *(Figure 4D)*. In conclusion, in two independent experiments, oral inoculation of both viruses resulted in effective infection of male and female mosquitoes, with titers comparable to those observed after direct injection *(see figure 3A),* albeit in a smaller proportion of individuals. While NEGV was scarcely detected in saliva, AMV1 was expectorated in the majority of orally inoculated females, suggesting that oral transmission may represent a route of horizontal transmission for this virus.

### No evidence for maternal vertical transmission of AMV1 and NEGV in *Culex pipiens*

As ISVs are often considered to rely on vertically transmission, we assessed whether AMV1 and NEGV can be maternally transmitted to the offspring. Female *Cx. pipiens* were allowed to mate for several days with uninfected males before oral inoculation with AMV1 or intrathoracic injection with either AMV1 or NEGV. Nine days after oral inoculation or three days after injection, mosquitoes were offered a blood meal to stimulate egg development and allowed to individually oviposit in small cages. Egg rafts were collected and reared to adulthood, and viral presence was assessed by RT-qPCR *(Supplemental figure 5A)*. Neither NEGV nor AMV1 RNA was detected in the emerging adult F1 progeny from injected females (NEGV transovarial transmission 0%, 95% CI 0–35.4; AMV1 0%, 95% CI 0–39.0) or AMV1 orally inoculated females (0%, 95% CI 0–17.6; *Supplemental figure 5B*). The infection status of the females associated with each reared egg raft (<2 days after egg-raft deposition) was confirmed with RT-qPCR. Notably, for the mosquitoes inoculated by intrathoracic injection, only few blood-fed females had deposited egg rafts that hatched, and therefore transovarial transmission after injection was only assessed from six (AMV1) or seven (NEGV) females, respectively. In conclusion, we found no evidence for maternal vertical transmission of AMV1 or NEGV.

### Systemic NEGV infection reduces WNV infection rates of *Culex pipiens*

As we observed that AMV1 and NEGV are prevalent in *Cx. pipiens*, a critical vector for the transmission of WNV in the Netherlands, we investigated whether these viruses could affect WNV vector competence. To this end, we infected female *Cx. pipiens* with either virus by intrathoracic injection. After three days, when viral titers were previously found to peak *(Figure 3A)*, mosquitoes were offered a blood meal containing 2 x 10^7^ TCID_50_/ml of a WNV isolate originally obtained from a common chiffchaff *(Phylloscopus collybita)* in the Netherlands in 2020 *(Figure 5A)*. After 7 and 14 days, mosquito bodies were harvested and WNV infection status was determined with culture on Vero cells. WNV titers were subsequently determined for WNV-positive samples using end-point dilution assays *(Figure 5A)*. The experiment was initially performed twice with both viruses and subsequently repeated a third time with only NEGV.

**Figure 5:**
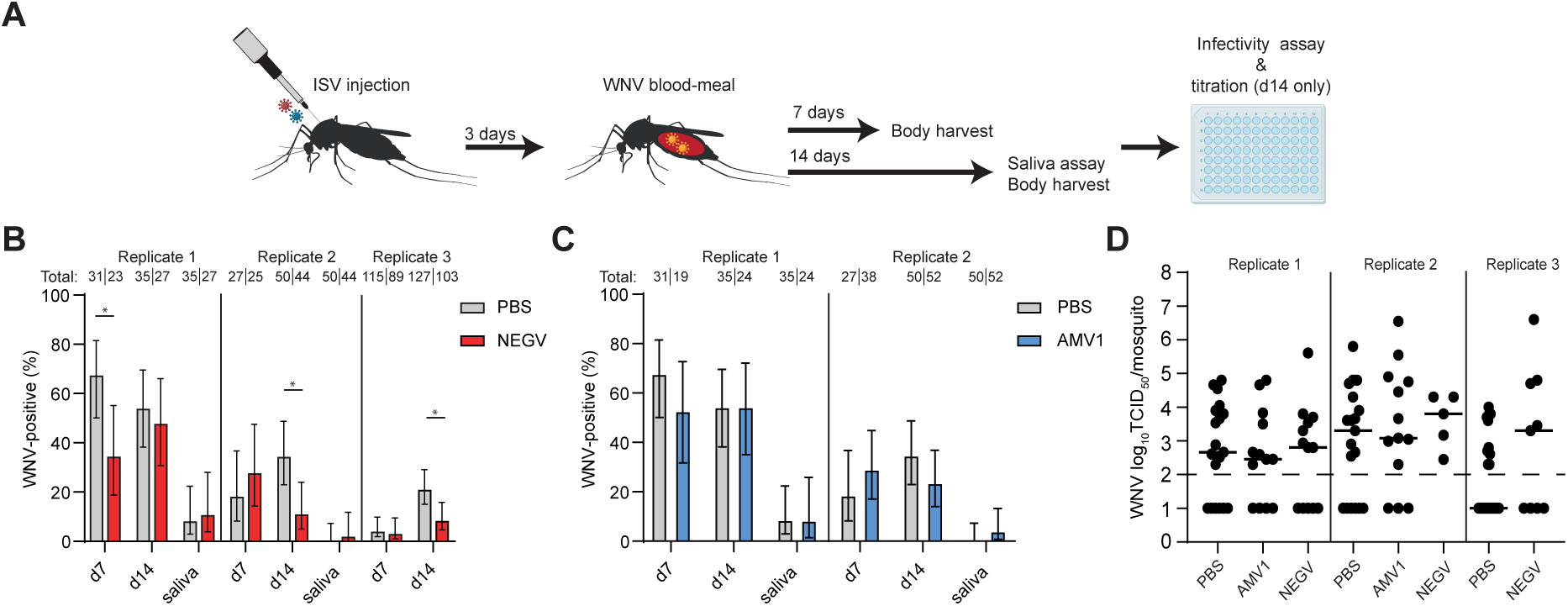
Systemic NEGV infection reduces WNV infection rates in *Culex pipiens*. A) Outline of the experiment. Mosquitoes were intrathoracically inoculated with either NEGV or AMV1, or PBS as a control, and offered a WNV-spiked blood meal after three days. Bodies were harvested 7 days after WNV challenge, and both bodies and saliva were harvested at day 14. WNV infection was assessed using an infectivity assay on Vero cells. Viral titers in WNV-positive body samples collected at day 14 were quantified by end-point dilution assay. B–C) Percentage of WNV positive mosquitoes in NEGV (B) and AMV1 (C) infected mosquitoes at the indicated time points. The PBS-control group in B and C is identical. The total number of mosquitoes in each group are indicated. Error bars indicate 95% confidence intervals. Significant differences are indicated with an asterisk (*p* < 0.05; Fisher’s exact test). D) WNV titers in mosquito bodies at day 14 post infection across the three replicate experiments. Horizontal lines indicate the median, and the dashed line indicates the TCID_50_ calculation limit.

The proportion of WNV-infected mosquitoes was significantly lower in NEGV-infected females compared to the PBS mock control at either 7 days (replicate 1: *p* = 0.0268) or 14 days (replicate 2: *p* = 0.0139, replicate 3: *p* = 0.0105) after WNV infection, but not at the other time point in each replicate or in AMV1-infected females *(Figure 5BC;* Fisher’s exact tests *p* > 0.05). Therefore, while NEGV consistently reduced WNV infection rates, the timing of this effect varied between experimental replicates. Logistic regression was used to evaluate the overall impact of NEGV and AMV1 on WNV infection, including the harvest time-point (day 7, day 14) and experimental replicate (1,2,3) as additional covariates in the model. After adjusting for the covariates, mosquitoes infected with NEGV had significantly reduced odds of WNV infection (NEGV odds ratio (OR) = 0.4704, 95% CI 0.3045 – 0.7170, *p* = 0.0005), corresponding to an estimated 46% reduction in the probability of WNV infection. In contrast, AMV1 infection, despite reaching higher viral titers than NEGV after intrathoracic inoculation, did not significantly affect the probability of WNV infection (AMV1 OR = 0.8046, 95% CI 0.4812 – 1.343, *p* = 0.4057), suggesting that the observed effect was not a general consequence of viral infection or high viral titers.

Notably, the proportion of WNV-infected mosquitoes in the PBS-injection control group differed significantly between replicates on both day 7 and day 14 and increased between these time points only in replicate 3 (Figure 5B; Fisher’s exact tests *p* < 0.05). Additionally, WNV titers in engorged mosquitoes harvested directly after blood feeding were significantly different between replicate experiments (Kruskal-Wallis, *p* = 0.0058) *(Supplemental figure 6)*. We hypothesize that the differences in the timing of the protective effect of NEGV on WNV infection rates may be due to variation in WNV infection dynamics between the replicate experiments, potentially resulting from differences in WNV susceptibility between mosquito generations and small differences in inoculum titer between replicates *(Supplemental figure 6)*. No significant changes in median WNV titers were observed between ISV-infected and PBS-injected mosquitoes on day 14 in any of the replicates (figure 5D; Kruskal-Wallis *p* > 0.05 (replicate 1 and 2); Mann Whitney U *p* > 0.05 (replicate 3)). In the first two replicates, we also evaluated whether WNV transmission potential was affected by ISV infection through culture of the saliva at day 14 *(Figure 5A)*. However, saliva infection rates were low (< 10%) in both replicates *(Figure 5BC),* yielding insufficient numbers of positive saliva samples for a robust comparison between groups. NEGV, but not AMV1, was therefore associated with decreased WNV infection rate in *Cx. pipiens* females, while viral loads in WNV-positive mosquitoes were unaffected.

## Discussion

Although great progress has been made in elucidating the diversity and abundance of ISVs in mosquitoes, our knowledge of their ecology and impact on arbovirus transmission is limited. In this study, we identified two ISVs, AMV1 and NEGV, that were prevalent in *Cx. pipiens* across the Netherlands. The obtained AMV1 isolates clustered with high sequence similarity alongside previously reported strains, while the NEGV isolate formed a distinct cluster separate from the majority of NEGV sequences. We were able to infect *Cx. pipiens* with both viruses using two infection routes, intrathoracic injection and oral inoculation with a virus-spiked sugar source, and observed effective expectoration of AMV1 with the saliva, suggesting a potential oral horizontal transmission route. In contrast, we found no evidence of vertical transmission for either virus. We also report that systemic infection with NEGV, but not AMV1, reduced WNV infection rates in experimentally infected *Cx. pipiens* mosquitoes.

Several viruses from the negevirus and mesonivirus taxa have been suggested to restrict arbovirus replication in cell lines *(Agboli et al., 2023; Carvalho et al., 2024; Patterson et al., 2021; Ribeiro et al., 2024; Ye et al., 2020)* and transmission by mosquitoes *(Ye et al., 2020)*. Specifically, NEGV infection has been reported to reduce or delay the replication of five alphaviruses in *Ae. albopictus* C7/10 cells *(Patterson et al., 2021)*. However, an acute ISV infection resulting in CPE *(Patterson et al., 2021)* in a cell line deficient for RNA interference *(Morazzani et al., 2012)* may not be a representative infection model to study the interaction with arboviruses *(Willemsen et al., 2025)*. To our knowledge, this is the first report on the effects of two widespread ISVs, AMV1 and NEGV, on arbovirus infection *in vivo*. Although intrathoracic injection of either virus resulted in effective long-term (> 14 days) infection of a laboratory *Cx. pipiens* colony, WNV infection was significantly reduced in mosquitoes systemically infected with NEGV. WNV infection rates were reduced approximately two-fold across three experimental replicates with different mosquito generations, while titers in infected mosquitoes remained unaffected. In-depth temporal studies in key tissues will be required to elucidate at which stage NEGV impacts WNV infection and to determine the underlying mechanism. With our experimental design, we aimed to replicate a naturally occurring ISV-arbovirus interaction. We have used ISV and WNV isolates from the Netherlands and studied their interaction in a locally obtained mosquito colony of *Cx. pipiens*, a local vector for WNV *(Münger et al., 2025; Sikkema et al., 2020)* in which the two ISVs were prevalent (3–7%). We speculate that the broad distribution of NEGV in *Cx. pipiens* in the Netherlands may impact WNV transmission, and we suggest to further study the spatial and temporal dynamics of NEGV. Noteworthy, the intrathoracic injection model used in this study to ascertain consistent infection, may not be fully representative of natural infections. The use of additional infection models, including oral NEGV inoculation, and comparison of tissue tropism and titers between experimentally infected mosquitoes and wild-caught mosquitoes will be important to further evaluate the observed interaction between these ISVs and WNV.

Although mesoniviruses and negeviruses have been frequently identified in mosquitoes and other insects, their transmission has been rarely studied *(Ye et al., 2020)*. We found no evidence for maternal vertical transmission of either ISV after intrathoracic injection of females, despite both NEGV and AMV1 replicating to high titers (median 1 x 10^7^ TCID_50_ and 3.16 x 10^9^ TCID_50_, respectively). Importantly, as we only evaluated the progeny from a limited number of infected female mosquitoes, it remains possible that vertical transmission occurs at low frequency. However, none of the progeny from a larger number of females orally inoculated with AMV1 were found to contain the virus, despite the high titers observed in AMV1-infected mosquitoes (14 dpi median 6.58 x 10^8^ TCID_50_/mosquito). We therefore tentatively suggest that neither virus is effectively vertically transmitted from mother to offspring in *Cx. pipiens.* Importantly, it should be investigated whether transmission dynamics for these viruses are effectively represented by our artificial infection models. For cell-fusing agent virus and Culex flavivirus, both insect-specific flaviviruses, high vertical transmission rates have been reported for naturally infected wild-caught mosquitoes *(Saiyasombat et al., 2011)* or persistently infected laboratory colonies *(Bolling et al., 2012; Contreras-Gutierrez et al., 2017; Logan et al., 2022; D. K. Nag & K. J. Efner, 2024)*, yet transmission rates were low or absent after intrathoracic inoculation in laboratory colonies *(D. K. Nag & K. Efner, 2024; Saiyasombat et al., 2011; Zhou et al., 2023)*. Assessing maternal vertical transmission for AMV1 and NEGV in naturally infected field-collected mosquitoes may help to further evaluate its importance. In addition, as paternal vertical transmission has been observed for several ISVs *(Cross et al., 2020; Logan et al., 2022)* and uninfected males were used in our experiments, we cannot rule out that vertical paternal transmission occurs for these viruses.

The detection of highly similar AMV1 sequences in diverse mosquito species *(Figure 1C) (Camp et al., 2018; Newton et al., 2020; Zirkel et al., 2011)*, in some cases from the same geographical area *(Newton et al., 2020; Vasilakis et al., 2014; Zirkel et al., 2011)*, strongly supports a horizontal transmission mode. We report that oral inoculation of *Cx. pipiens* with a high-titer AMV1 sugar solution resulted in effective infection and expectoration of AMV1 in the saliva, indicating a potential for oral horizontal transmission. Notably, whether oral acquisition occurs at titers representative of sugar sources containing expectorated virus remains to be explored in future studies. Prior attempts to orally infect mosquitoes with ISVs, using either virus-spiked blood *(Hall-Mendelin et al., 2016; Joseph et al., 2023; Lutomiah et al., 2007; Peinado et al., 2022; Vasilakis et al., 2013)*, PBS *(Jagtap et al., 2023)* or sugar solutions *(Heinig-Hartberger et al., 2023; Peinado et al., 2022)* have mostly been ineffective or unsuccessful, with the majority of studies performed with insect-specific flaviviruses. Notably, sugar feeding critically differs from blood feeding as sugar is stored in the crop before entering the midgut, which introduces an additional tissue that viruses could infect and disseminate from. In line with potential oral transmission, several ISVs have been found to be present in either the salivary glands *(Jagtap et al., 2023; Olmo et al., 2023; Saiyasombat et al., 2011)* or the saliva *(Bolling et al., 2015; Goenaga et al., 2015; Heinig-Hartberger et al., 2023; Joseph et al., 2023; Peinado et al., 2022)*. However, the amount of infectious virus particles in the saliva has been rarely evaluated and virus expectoration was observed to be either sporadic or in low quantities. The importance of quantifying infectious virus particles is illustrated by our detection of NEGV RNA in a significant proportion of saliva samples, despite low infectious titers. Importantly, although oral acquisition and saliva expectoration would be compatible with dual-host arthropod-borne transmission and despite a recent study detecting AMV1 in horses *(Jurisic et al., 2025)*, we believe that the existence of a vertebrate amplifying host is unlikely. Apart from this recent report, mesoniviruses have been exclusively detected in insects *(Morais et al., 2022; Vasilakis et al., 2014)* and isolates, including those of AMV1, were not found to replicate in a wide range of vertebrate cell lines *(Diagne et al., 2020; Kuwata et al., 2013; Wang et al., 2017; Warrilow et al., 2014; Zirkel et al., 2013)*. Furthermore, its detection in mosquitoes with varying vertebrate feeding preferences (e.g. amphibian-feeding *Uranotaenia unguiculata* and ornithophilic or mammophilic *Cx. pipiens (Camp et al., 2018; Rodríguez-Valencia et al., 2025)*) would require AMV1 to infect a broad range of vertebrates. We therefore hypothesize that infectious AMV1 particles could be expectorated in floral nectar sources by mosquito feeding, which could subsequently be horizontally transferred to individuals co-feeding or subsequently feeding from the same source. Indeed, the detection of AMV1 RNA in honey-soaked FTA cards in mosquito traps supports that naturally infected mosquitoes expectorate AMV1 on food sources *(Birnberg et al., 2020; Camp et al., 2018; Newton et al., 2020)*.

Like AMV1, NEGV has been detected in mosquitoes from multiple genera *(da Silva Ferreira et al., 2020; da Silva Ribeiro et al., 2022; De Coninck et al., 2024; Ferreira et al., 2013; Fujita et al., 2017; Pettersson et al., 2019; Sadeghi et al., 2018; Vasilakis et al., 2013; Wang et al., 2024)*, suggestive of horizontal transmission routes. However, based on our experiments, NEGV does not appear to be expectorated in relevant titers in floral nectar sources. Notably, the presence of NEGV in saliva was only evaluated 14 days after inoculation, a time point in which body titers have already decreased from its peak at day 3. We therefore cannot rule out that NEGV expectoration is higher at earlier timepoints. As of now, it remains unclear how NEGV is transmitted within and between mosquito species and alternative horizontal transmission routes, such as larval cannibalism, the contamination of water bodies, or transmission through mites, should be further investigated.

Overall, our study identified that two globally dispersed ISVs are prevalent in *Cx. pipiens* mosquitoes in the Netherlands. Our NEGV isolate was found to reduce WNV in experimentally infected *Cx. pipiens*. The AMV1 isolate was able to infect *Cx. pipiens* orally with ingestion of a sugar meal and expectorate infectious virus particles with the saliva, indicating the potential for this virus to be horizontally transmitted by feeding on sugar sources, a transmission route that is mostly unexplored for mosquito viruses.

## Acknowledgments

We thank all laboratory members and the One Health Pact consortium for discussions, and the volunteer bird ringers for their aid in collecting adult mosquitoes. This work was financially supported by the project ‘Preparing for vector-borne virus outbreaks in a changing world: A One Health Approach’ (NWA.1160.18.210), financed by the Dutch Research Council (NWO). Figures 1A, 5A and S6A have been generated using mosquito, virus, culture plate and sequencing machine images from BioRender.com.

## Data availability

New viral sequences have been deposited in Genbank under accession numbers PX310638–PX310644. All other relevant data are within the article and its supplemental material.

## Author contributions

Tom van der Most, Conceptualization, Data curation, Formal analysis, Investigation, Visualization, Writing – original draft, Writing – review and editing

Wessel Willemsen, Formal analysis, Investigation, Writing – review and editing

Michelle Schinkel, Formal analysis, Writing – review and editing

Megan A Wallace, Formal analysis, Writing – review and editing

Charlotte Linthout, Investigation, Writing – review and editing

Rody Blom, Resources, Writing – review and editing

Louie Krol, Resources, Writing – review and editing

Bas B Oude Munnink, Investigation, Writing – review and editing

Reina S. Sikkema, Resources, Writing – review and editing

Maarten Schrama, Resources, Supervision, Writing – review and editing

Sander Koenraadt, Resources, Supervision, Writing – review and editing

Jelke J. Fros, Supervision, Writing – review and editing

Pascal Miesen, Conceptualization, Supervision, Writing – review and editing

Gorben P. Pijlman, Supervision, Writing – review and editing

Ronald P. van Rij, Conceptualization, Funding acquisition, Project administration, Supervision, Writing – original draft, Writing – review and editing

## Materials & Methods

### Cell lines and viruses

*Aedes albopictus* C6/36 cells were maintained at 27 °C in two different media and passaged twice a week. For virus isolation and preparation of preliminary virus stocks, C6/36 cells were grown in Schneider’s Drosophila medium (Gibco) supplemented with 10% heat-inactivated fetal bovine serum (FBS; Gibco), 50 U/ml penicillin (Gibco) and 50 µg/ml streptomycin (Gibco) (referred to as supplemented Schneider’s). The remainder of the experiments were performed with C6/36 cells grown in Leibovitz’s L-15 medium (Sigma) supplemented with 10% heat-inactivated FBS, 1% non-essential amino acids (Gibco), 2% tryptose phosphate broth (Sigma), 50 U/ml penicillin (Gibco) and 50 µg/ml streptomycin (Gibco) (referred to as supplemented L-15). African green monkey kidney Vero E6 cells were maintained at 37 °C and 5% CO_2_ in Hepes-buffered Dulbecco’s Modified Eagle Medium (DMEM; Gibco) supplemented with 100 U/ml penicillin, 100 µg/ml streptomycin (Sigma-Aldrich) and 10% heat-inactivated FBS (referred to as supplemented DMEM).

A lineage 2 WNV strain (Genbank accession nr. OP762595) isolated from a common chiffchaff (*Phylloscopus collybita*) in 2020 in the Netherlands (WNV-NL2020) was grown and titrated by end-point dilution assay on Vero cells cultured in supplemented DMEM.

### Mosquito trapping

Mosquitoes were trapped in 2020 across the Netherlands *(Supplemental table 1*–*2)* using molasses fermentation-baited BG-Pro traps as part of a national effort to detect arboviruses *(Krol et al., 2023; Sikkema et al., 2020)*. Mosquitoes morphologically identified as female *Cx. pipiens* or *Cx. torrentium* were pooled (1–10 individuals) and stored at -20 °C. Although adult *Culex pipiens* are practically indistinguishable morphologically from *Cx. torrentium*, previous studies in the Netherlands with CO_2_-baited traps, in which the two species were distinguished molecularly, caught *Cx. torrentium* only rarely *(Blom et al., 2024; Vogels et al., 2016; Vogels et al., 2015)*. The vast majority of caught mosquitoes are therefore likely *Cx. pipiens s.s.* and will be referred to as *Cx. pipiens* in the manuscript. Mosquito pools in 1 ml MEM Hank’s Balanced Salts medium (Gibco) supplemented with 2.4X penicillin/streptomycin (Capricorn Scientific; 240 U/ml penicillin, 240 µg/ml streptomycin), 300 µg/ml gentamicin (Life Technologies/Invitrogen), 25 mM Hepes (Capricorn Scientific), 0.02 mg/ml Polymyxin B Sulphate (Merck), 0.01 mg/ml Nystatin (Gibco), 5 mg/ml Lactalbumin enzymatic hydrolysate (Merck), 12% v/v glycerol (Sigma-Aldrich), and with one 1/4” ceramic sphere (MP Biomedicals) were bead-beaten for 1 min using a FastPrep-24 5G Homogenizer (MP Biomedicals) at 5 meters per second and spun down afterwards at 13,000 *g* for 2 min. Unfiltered homogenates were stored at -80 °C. For RT-PCR screening, 900 µl TRI-Reagent was added to 100 µl homogenate.

Additional trapping was conducted in the city of Wageningen (51.969751 lat., 5.648677 long.; *Supplemental table 1*) using a mix of unbaited and molasses fermentation-baited BG-Pro traps, and mosquitoes were stored at -20 °C. Individual morphologically identified female *Cx. pipiens* were transferred to a sealed 96-well plate with zirconia beads (1 mm; Biospec Products) and 80 µl PBS and subsequently bead-beaten in a Mini Beadbeater 96 (Biospec) at maximum speed for 10 seconds. Samples were briefly pelleted and 150 µl PBS was added. Six pools were made *(Supplemental table 1)*, each containing 50 µl homogenate from twelve individual mosquitoes, and subsequently filtered through 0.2 µm cellulose acetate filters and stored at -80 °C.

### Isolation of viruses from mosquito pools

Virus isolation was performed on three pools of mosquitoes caught in a nature area in the municipality of Haarzuilens as part of the nationwide screening, and on six pools from the additional trapping in Wageningen *(Supplemental table 1)*. For the samples from the nationwide screening, 20 µl of unfiltered mosquito homogenate was 30-fold diluted with 580 µl supplemented Schneider’s medium and filtered through 0.2 µm cellulose acetate filters. Subsequently, 500 µl of filtered homogenate, either without further dilution or after an additional 10-fold or 100-fold dilution in supplemented Schneider’s medium, was used to inoculate C6/36 cells seeded the previous day in 12-well plates in 1 ml of supplemented Schneider’s medium. For the samples from the additional trapping, 100 µl of the pooled homogenate was diluted in 200 µl unsupplemented Schneider’s medium to inoculate C6/36 cells seeded one day earlier in 24-well plates, and 700 µl supplemented Schneider’s medium was added after a 2-hour incubation. The initial inoculation of C6/36 cells with mosquito homogenate constituted passage 1. Inoculated cells were inspected daily for signs of CPE, and culture supernatant was harvested upon the appearance of CPE, or after 7–8 days and stored at -80 °C or immediately used for re-infection. At least three passages on C6/36 cells were performed with all pools, and cultures were scored negative if no CPE was observed after four passages. Images were made using a ZEISS Axio upright microscope (Carl Zeiss) under brightfield conditions using a ZEISS Axiocam 202 mono camera. Control wells were inoculated with uninfected spent culture medium from C6/36 cells. At passage three (pools from Haarzuilens) or four (pools from Wageningen), 5 µl culture supernatant from CPE-positive cultures was used to inoculate C6/36 cells grown in T25 flasks. CPE was observed after two or three days, and medium was harvested for the preparation of preliminary virus stocks for Nanopore sequencing. The remaining undiluted pooled mosquito homogenates were stored at -80 °C. For RNA isolation and RT-PCR confirmation, 1 ml RNA-Solv (Omega Bio-tek) was added to 50–100 µl homogenate.

### Nanopore library preparation and sequencing

RNA was extracted from 200 µl preliminary virus stock with 800 µl TRIzol LS reagent (Ambion), including a SINV-GFP virus stock as a positive control (pTE3-2J-GFP; *(Saleh et al., 2009)*) and culture medium from uninfected cells as a negative control. Samples were incubated for 10 min on ice with 200 µl chloroform prior to phase separation by 15 min centrifugation at 16,000 *g*. RNA in the aqueous phase was precipitated with 500 µl isopropanol and 15 µg glycogen (Invitrogen) for 10 min at room temperature and centrifuged for 10 min at 16,000 *g*. Pellets were washed twice with 70% ethanol, air-dried, and dissolved in 12 µl Milli-Q water. cDNA was made using the SuperScript IV first-strand synthesis system (Invitrogen) according to the manufacturer’s instructions with minor adjustments. RNA was incubated with 10 µM random hexamers and 10 µM dNTP for 5 min at 95 °C prior to cDNA synthesis using 200 U of SuperScript IV (Invitrogen) for 5 min at 25 °C, 15 min 50 °C, 2 min 94 °C and 2 min on ice. Second-strand synthesis was performed with 10 U of Large Klenow fragment DNA polymerase I (New England Biolabs; NEB) for 1h at 37 °C, followed by a 10 min incubation at 75 °C. The DNA concentration was measured using the Qubit dsDNA HS assay kit (Invitrogen). The NEBnext Ultra II End repair and dA tailing kit (NEB) was used for 100 ng DNA, incubating for 5 min at 20°C and 5 min at 65°C, followed by DNA purification with 60 µl AMPure XP beads (Beckman Coulter). Ten µl of barcode adapters from the PCR barcoding kit (SQK-PBK004; Oxford Nanopore Technologies, ONT) were ligated to 15 µl end-prepped DNA with 25 µl Blunt/TA ligase Master Mix (NEB) for 10 min at RT, followed by two sequential DNA purifications with 20 µl AMPure XP beads. The LongAMP Hot Start Taq 2X master mix (NEB) was used for PCR with barcode primers (ONT) on 18 µl adapter-ligated DNA in a final volume of 50 µl. Cycle conditions were 3 min at 95°C, 28 cycles of 15 sec at 95°C, 15 sec at 56°C, 6 min at 65°C, followed by a final extension for 6 min at 65°C and purification with 30 µl AMPure XP beads. Library quantity and size profile were investigated with the Qubit dsDNA HS assay kit (Invitrogen) on a Qubit fluorometer (Turner Biosystems) and the Bioanalyzer High Sensitivity DNA Kit (Agilent) on a DNA 1000 Bioanalyzer (Agilent), respectively. Libraries were pooled and sequenced on a GridION device (ONT). Contigs were made and identified from FASTQ files on the Genome Detective Virus Tool webpage (www.genomedetective.com/app/typingtool) in December 2021 *(Vilsker et al., 2019)*. Obtained viral genome sequences for AMV1 and NEGV were deposited on Genbank under accession numbers PX310638–PX310644.

### ISV virus stock generation

As NEGV was isolated from mosquito pools co-infected with either AMV1 (pool HZ1) or both AMV1 and UMAV (pool WG5; *see Table 1*), serial dilution was used to obtain stocks containing single viruses. C6/36 cells seeded in 96-well plates were inoculated with 10-fold serially diluted virus stocks with eight replicates. After 6–7 days, cells were scored for CPE and supernatant of the CPE-positive wells of the highest dilutions, as well as 2–3 subsequent CPE-negative dilutions, were used to inoculate fresh C6/36 cells in 96-well plates. After 6–7 days, the CPE-positive well from the highest dilution was used to infect fresh C6/36 cells in 24-well plates. Cells and supernatant were harvested separately after three days, with total RNA isolated from the cells and RT-PCR used to detect viral RNA. Cells from one well from pool HZ1 were positive for NEGV and negative for UMAV and AMV1, and the associated supernatant was used to generate virus stocks. For AMV1, the WG3 virus stock (only containing AMV1) was used to generate a new stock. The preliminary virus stocks were titrated on C6/36 cells with 4–8 replicates, as described below. C6/36 cells were then inoculated with the preliminary virus stocks at an MOI of 0.01. After two (Negevirus) and three (AMV1) days, cells and culture supernatant were harvested. Medium was filtered through a 0.2 µm filter, aliquoted, and stored at -80 °C as virus stocks. Cells were lysed in 1 ml TRI Reagent for RNA isolation to confirm with RT-PCR that the viral stocks contain only one virus *(Supplemental figure 7)*. The obtained NEGV stock was designated Negev virus-Culex pipiens-Haarzuilens-2020 (in short NEGV_HZ) and the AMV1 stock Alphamesonivirus 1-Culex pipiens-Wageningen-2020 (in short AMV1_WG). Stocks were titrated on C6/36 cells with eight replicates.

### RNA isolation

Cells and mosquito homogenates were lysed with phenol-based lysis reagents (TRIzol, TRI Reagent or RNA-Solv) in a total volume of 1 ml as specified in the respective sections. For phase separation, 200 µl chloroform was added, the sample was thoroughly mixed and centrifuged for 15 min at 16,000 *g*. RNA in the aqueous phase was precipitated with 500 µl isopropanol at room temperature for 15 min, including 15 µg glycogen (Invitrogen) for samples with low expected RNA yields. Samples were centrifuged for 20 min at 16,000 *g*, the isopropanol was removed, and pellets were washed with 70–80% ethanol. Ethanol was removed and the pellet was dissolved in RNase-free water by incubation at 55°C for 5 min. Individually stored whole mosquitoes were bead-beaten in a Mini Beadbeater 96 (Biospec) at maximum speed for 10 sec in 500 µl TRIzol (Invitrogen) and RNA was extracted with the protocol above at half volume. RNA quality and concentration was determined using a NanoDrop ND-1000 spectrophotometer.

### Reverse transcription PCR

cDNA was made with the Taqman reverse transcription kit (Applied Biosystems) according to the manufacturer’s standard protocol using a maximum of 1000 ng RNA as input and random hexamers as primers. For mosquito pool screening, RNA input was estimated to range from 70–1000 ng based on a subset of samples. The GoTaq Flexi PCR kit (Promega) was used for end-point PCRs using the manufacturer’s protocol with the green GoTaq flexi buffer, adjusting the reaction volume to 20 µl.

Input was 1 µl undiluted cDNA. PCR products were electrophoretically separated on agarose gels and visualized using ethidium bromide. Primer sequences are listed in supplemental table 3. The AMV1_prev and NEGV_prev/NEGV_prev2 primer sets were used for screening of wild-caught mosquito pools and to verify the absence of the viruses in the *Cx. pipiens* colony. These primer sets were designed to amplify all full-length sequences of AMV1 and NEGV deposited in GenBank (February 2023), selecting regions with mismatches to the reference genomes of AMV2–11 (NC_038296, NC_038297, NC_023986, NC_020899, NC_043489, NC_043488, NC_020901.1, NC_020900, NC_036586, NC_040534) or a selection of other proposed negevirus species (NC_040813, NC_025357, NC_023440, NC_034153, NC_034158, NC_034155, NC_030743, NC_034154, NC_034152, NC_040636, NC_034569), respectively. The AMV1_NL primer set was designed on the AMV1 sequence of WG6, the NEGV_NL1 (for all qPCRs) and NEGV_NL2 primer sets on the NEGV sequence from WG5, and the UMAV_NL primer set on the segment 1 sequence of WG6 *(van der Most et al., manuscript under review)*. These primer sets were used in all other PCRs and qPCRs. Three RPL5 primer sets were used as a positive control for RNA quality, designed on *Ae. albopictus* RPL5 (AealRPL5; for C6/36 cells), *Cx. quinquefasciatus* RPL5 (CqRPL5; for virus confirmation in mosquito pools used for culturing), and an intron-spanning primer set for use with multiple mosquito species (GenRPL5). The GenRPL5 primer set was used for screening of wild-caught mosquito pools and all qPCRs. Pools from which neither AMV1, NEGV or RPL5 could be amplified were removed from the analysis of the wild-caught mosquito screening *(Supplemental table 2)*. In all screenings, positive controls (cells infected with AMV1 and NEGV virus stocks) and negative controls (uninfected *Ae. aegypti* mosquito cDNA, *Cx. pipiens* cDNA, and water) were included.

### Prevalence estimation and minimum infection rate

Estimated NEGV and AMV1 prevalences and their 2-log likelihood bounds were inferred from presence/absence data across pools of varying sizes using maximum likelihood, under a model of pooled Bernoulli trials *(Speybroeck et al., 2012; Webster et al., 2015)*. The MIR was calculated as the number of positive pools divided by the total number of tested mosquitoes times one thousand.

### qPCR

The GoTaq qPCR SYBR mastermix (Promega) was used according to the manufacturer’s instructions, adjusting the reaction to half volume (10 µl). Input was 2.5 µl of 5x diluted cDNA. qPCRs were run on a LightCycler 480 instrument (Roche) with cycle conditions: 5 min 95°C, followed by 40 cycles of 5 sec 95°C, 10 sec 60°C, 20 sec 72°C. Expression of target genes relative to RPL5 was calculated using the 2^-ΔCt^ method. All measurements were accompanied with positive controls (cDNA of cells or mosquitoes infected with AMV1 or NEGV) and negative controls (uninfected *Cx. pipiens* cDNA, water). Samples without an appropriate melting curve or with Ct values >35 were considered negative.

### Mosquito rearing

*Culex pipiens* egg rafts were previously collected in the summer of 2020 in oviposition traps near chicken coops in Wageningen, the Netherlands *(Linthout et al., 2026)*. Larvae biotyped as *Cx. pipiens pipiens (Vogels et al., 2015)* were used to set-up a colony. Mosquitoes were maintained at 23 °C, approximately 60% relative humidity with a 16:8 light:dark photoperiod for all experiments, with access to 6% D(+) glucose monohydrate in water solution *ad libitum*, unless specified otherwise.

To verify absence of persistent infections in the colony, fifteen individual mosquitoes (twelve females, three males) from the colony were individually homogenized with 10–20 zirconia beads (1 mm) in either 500 µl TRI-reagent (10 individuals) or 200 µl PBS (5 individuals) in a Mini Beadbeater 96 (Biospec) at maximum speed for 10 seconds. Homogenates in medium were further diluted with 100 µl PBS, and 100 µl was mixed with 900 µl TRI-Reagent. 150 µl of remaining homogenate was pooled and filtered through an 0.2 µm cellulose acetate filter. C6/36 cells seeded one day prior were infected with 100 µl pooled homogenate mixed with 200 µl unsupplemented medium. After 2 hours, medium was replaced with supplemented L-15 medium. After seven days, culture medium was passaged on fresh C6/36 cells and cultured for another seven days. No CPE was observed. RNA was extracted from the 15 individual mosquitoes, pooled to create three pools of five mosquitoes and verified to be negative for AMV1 and NEGV by RT-PCR *(Supplemental figure 4)*.

### Mosquito ISV infections

Lab-reared *Cx. pipiens* were 2–7 days old for all injections. AMV1_WG and NEGV_HZ stocks were diluted with PBS to a concentration of 1000 TCID_50_/69 nL and stored at -80 °C. Mosquitoes were sedated with CO_2_ and injected intrathoracically with 69 nL PBS or PBS-diluted virus stock on a CO_2_ pad using pulled paraffin oil-filled 3.5” Drummond glass needles (#3-000-203-G/X) with the Drummond Nanoject II microinjector. All materials were thoroughly cleaned with 70% ethanol before injecting a different virus on the same day. Sedation time for all mosquitoes was kept below 30 min.

*Culex pipiens* were 2–11 days old on the days of oral inoculation. Mosquitoes were starved prior to the experiment by replacing sugar water with water (for 1–2 days) and/or removing liquid completely (0– 1 days). A 12% D(+) glucose monohydrate solution in Milli-Q water was mixed 1:1 with AMV1_WG stock (final concentration 2.81 x 10^9^ TCID_50_/ml), NEGV_HZ stock (final concentration 1.73 x 10^8^ TCID_50_/ml), or supplemented L-15 medium, each additionally containing a 1:400–1:1000 final concentration of green food-coloring dye. Up to 35 mosquitoes were placed in 50 mm diameter x 100 mm *Drosophila* tubes with foam plugs (Carl Roth). Virus-sugar suspensions (50–100 µl per vessel) were pipetted past the foam plug and mosquitoes were allowed to feed for up to 2–6 hours. Sugar-fed mosquitoes were selected based on the presence of clearly visible internal green dye in the abdomen.

### Time-courses and forced salivation assay

For time-course experiments, mosquitoes were sedated with CO_2_ at designated time points and individually stored at -80 °C in eppendorf tubes containing 10–20 zirconia beads (1 mm). For titration experiments, mosquitoes were placed in tubes with 100 µl of supplemented L-15 medium additionally containing 50 µg/ml gentamicin (Gibco) and 2.5 µg/ml amphotericin B (Gibco) (hereafter referred to as L-15 complete).

For saliva extraction, female *Cx. pipiens* were sedated with CO_2_ and immobilized by the removal of legs and wings. Mosquitoes were placed with their proboscis inside a 200 µl pipet tip filled with 5 µl of 50% (w/v) D(+) glucose monohydrate solution in Milli-Q water mixed 1:1 with FBS. After 45 min to 1.5 hours, mosquito bodies were placed in eppendorf tubes containing 10–20 zirconia beads (1 mm) and 100 µl L-15 complete medium and stored at -80 °C. The sugar solution containing saliva was transferred to eppendorf tubes with 55 µl L-15 complete medium and stored at -80 °C. In WNV co-infection experiments, mosquito bodies were placed in Eppendorf tubes with 10–20 zirconia beads (1 mm) and saliva was ejected in eppendorf tubes with 55 µl supplemented DMEM additionally containing 50 µg/ml Gentamicin (Gibco), 2.5 µg/ml amphotericin B and 2.1 µg/ml sodium deoxycholate (Fungizone; Gibco) (referred to as DMEM complete).

### ISV titrations and saliva culture

For AMV1 and NEGV titration of mosquito bodies, 11 µl of homogenate was 10-fold serially diluted in PBS prior to infection. For each dilution, 11 µl was added in duplicate to C6/36 cells seeded at 4–5% confluency 16–24h earlier in 96-well plates with 100 µl supplemented L-15 medium. Titrations were scored for CPE after 6–7 days.

Saliva was extracted at 14 days after intrathoracic injection (two replicate experiments) or oral inoculation with either AMV1 or NEGV. For saliva samples from injected mosquitoes in the first experimental replicate, 11 µl was added to C6/36 cells seeded in 96-well plates and scored for CPE at day 7. To enhance detection of NEGV-induced CPE, 11 µl supernatant was passaged onto fresh cells after 7 days, and CPE was scored after the second passage for analysis. Supernatant and cells were harvested after 7 days after one passage (for AMV1) or two passages (NEGV) for RNA isolation using TRI Reagent and RT-PCR confirmation. The saliva of three (out of 26) NEGV-injected mosquitoes were PCR-positive for both NEGV and AMV1 and were removed from analysis as the presence of both viruses prevented unambiguous attribution of any observed CPE to a specific virus. In the second experimental replicate and for saliva samples extracted from orally inoculated mosquitoes, 11 µl was 10-fold serially diluted in duplicate directly on C6/36 cells seeded in 96-well plates to additionally determine the virus titer in the saliva. For NEGV, titrations were passaged on day 7 and CPE was scored at day 14. No CPE was observed from bodies or saliva samples from control mosquitoes (injected with PBS or fed on sugar solution with supplemented L-15 medium).

In a small subset of samples, fungal or bacterial contaminations were observed at low dilutions in both replicates. Mosquito body samples with contaminations at up to 100-fold dilution without CPE at higher dilutions were scored negative. Notably, two saliva samples (out of 21) from NEGV-injected mosquitoes were removed from the analyses due to contaminations in the lowest dilution as virus-induced CPE was typically only observed at this dilution. Occasionally, a third unknown CPE phenotype deviant from those observed by AMV1 or NEGV infection, was observed in titration samples from both AMV1 or NEGV-infected mosquito bodies, which were removed from analysis. Removed samples comprised 0–3.33% of injected body samples and 5–18% of orally inoculated body samples, which is expected to slightly inflate the reported proportion of mosquitoes orally infected with AMV1, as AMV1 titers usually exceed the dilution in which deviant CPE was observed.

The viral titer was determined using the Reed & Muench method. The TCID_50_ calculation limit was estimated at 100 TCID_50_/mosquito and 6.5 TCID_50_/saliva. These values indicate the lowest titer that could theoretically be quantified in these samples. Samples showing CPE in at least one, but less than half of the replicates were given an arbitrary value of 10 TCID_50_ for mosquito bodies and 3 TCID_50_ for saliva samples.

### Vertical transmission experiment

Female lab-reared *Cx. pipiens* mosquitoes used for vertical transmission experiments were 2–11 days old at the day of infection and had been co-housed with uninfected males to allow mating prior to infection. Mosquitoes were either orally inoculated with AMV1 or injected with AMV1 or NEGV, as described above. A small subset of mosquitoes was harvested directly after infection and served as input controls to verify infection. A non-infectious chicken blood meal (KemperKip, The Netherlands) was provided with Hemotek membrane feeders nine days after oral inoculation or three days after injection to stimulate egg development. After one hour of blood feeding, mosquitoes were sedated with CO_2_ and blood-engorged mosquitoes were individually placed in 50 ml Falcon tubes. A damp cotton was placed at the bottom of the tubes and kept moist with Milli-Q water for females to lay eggs. A 15 mm diameter hole was made in the lids of the Falcon tubes, through which females were given 6% D(+) glucose monohydrate in water (w/v) in cotton throughout the experiment. Egg rafts were collected for 10 days and placed in a 50 ml Falcon tube filled with tap water containing Liquifry fish food (Interpet; 10 droplets per liter). Females associated with each egg raft were briefly sedated and stored at -20 °C. Hatched larvae were provided with a knifepoint of Tetramin baby fish food (Tetra GmbH, Germany) every 2 days. Prior to mosquito emergence, larvae were transferred to larger bucket containers half-filled with tap water. Up to 10 emerged mosquitoes were harvested (5 males and 5 females, if available) from each container when the majority of pupa had hatched and both male and female mosquitoes had emerged. F1 mosquitoes were stored individually at -20 °C and tested for the presence of AMV1 or NEGV with RT-qPCR.

### WNV co-infection experiments

Female lab-reared *Cx. pipiens* intrathoracically inoculated with either PBS, AMV1_WG or NEGV_HZ (three days post infection) were given a chicken blood meal containing 2 x 10^7^ TCID_50_/ml of WNV-NL2020 with Hemotek membrane feeders. Mosquitoes were briefly sedated with CO_2_ and engorged mosquitoes were selected for the experiments. Additionally, an aliquot of the blood meal as well as several engorged mosquitoes from each group were stored for quantification of the WNV inoculum. Mosquito bodies and saliva were harvested as described above on day 7 (bodies) and 14 (bodies and saliva) after WNV blood meal and stored at -80 °C until further processing.

WNV infection status for mosquito bodies and saliva was determined with an initial infection assay on Vero cells. The cells were seeded one day earlier in 96-well plates in 100 µl DMEM complete medium. Prior to sample addition, 40 µl culture medium was removed from the cells. On the day of infection, frozen mosquito bodies were placed for 2 min in a Bullet Blender Storm homogenizer (Next Advance) at maximum speed for partial homogenization and spun down for 1 min at maximum speed. For full homogenization, 100 µl DMEM complete medium was added followed by further homogenization for 2 min at maximum speed. Samples were afterwards centrifuged for 2 min at maximum speed. Cells were infected with 30 µl homogenated body or saliva sample, and after 2 hours medium was removed and replaced with 100 µl DMEM complete medium. Cells were checked for CPE on days 3, 4 and 7. WNV titers were determined in CPE-positive samples with end-point dilution assay *(see below)*.

For a subset of WNV-negative homogenates in the first two replicates, 100 µl homogenate was added to 900 µl TRIzol to verify ISV infection with RT-qPCR. Successful ISV infection was confirmed in all 31 tested NEGV-injected and all 32 tested AMV1-injected individuals, randomly selecting samples across time-points and replicates. RNA of non-inoculated ISVs was also detected in a proportion of samples. NEGV RNA was detected in AMV1-injected (25/32) and PBS-injected (16/31) mosquitoes, and AMV1 RNA was detected in NEGV-injected (31/31) and PBS-injected (26/31). In most cases, these detections occurred at Ct values above 30, with lower CT values for AMV1 observed in a subset of NEGV-injected (Ct 21–30; 12/31) and PBS-injected (Ct 28–30; 2/31) mosquitoes. In inoculated mosquitoes, homologous virus was detected at substantially lower Ct values (AMV1: Ct 10–15; NEGV: Ct 15–20), indicating that the majority of heterologous detections are consistent with cross-contamination during sample processing. Notably, three PBS-injected mosquitoes and two NEGV-injected mosquitoes contained Ct values for NEGV and AMV1, respectively, in the range observed after experimental inoculation. Importantly, the NEGV-associated reduction in WNV infection was also observed in a replicate experiment lacking AMV1.

### End-point dilution assay

End-point dilution assays were performed to determine WNV titers in samples that were CPE-positive in an initial infection assay *(see above)*. Vero cell suspensions were prepared by detaching the cells from a T75 flask with 3 ml of Trypsin-EDTA (Gibco), after which 33 ml of DMEM complete medium was added for a total of 36 ml. Homogenated mosquito body and saliva samples were thawed, vortexed, and 10-fold serial dilutions were made in DMEM complete medium to which the Vero cell suspension was added at a 1:1 ratio. Ten microliters from this mixture were plated in 6-fold in 60-well microtiter plates and cultured at 37 °C (Nunc, Roskilde, Denmark). The samples were scored at 4 and 7 dpi based on virus-induced CPE and the TCID_50_ was calculated with the Reed & Muench method. The TCID_50_ calculation limit was estimated at 1000 TCID_50_ /ml and 100 TCID_50_/mosquito. Samples showing CPE in at least one, but less than half of the replicates were given an arbitrary value of 10 TCID_50_ for mosquito bodies.

### Phylogenetic analyses

All nucleotide sequences and metadata were obtained from the NCBI Virus resource (www.ncbi.nlm.nih.gov/labs/virus/vssi/#/) for sequences identified as AMV1 (November 2024) and NEGV (February 2025). AMV1 sequences denoted as Kamphang Phet virus (KC807172–KC807174) and Bontang virus (KC807166–KC807169) were excluded due to a large insertion (180–575 bp) in the ORF1a sequence of these viruses and in accordance with recent phylogenetic analysis *(Morais et al., 2022)*. For the NEGV alignment, several ‘Negev-like viruses’ were additionally included in the analysis based on high nucleotide identity to the NEGV_HZ isolate (> 80%, BLASTn, May 2025). Nucleotide or amino acid sequences of full-length genomes were aligned with MUSCLE using MEGA11 *(Tamura et al., 2021)*. Sequences that contained many degenerate bases (MT247700, MT514350) were removed from the alignment. Alignments were visually inspected and positions with degenerate bases were removed from alignments. Maximum likelihood trees based on the GTR + G (5) + I nucleotide substitution model with 500 bootstraps using all sites were generated with MEGA11. Substitution models were chosen for having the lowest Bayesian Information Criterion. Percentage identity matrices were generated based on (translated) nucleotide alignments using the ClustalW2 package *(Madeira et al., 2024)* on the EMBL-EBI website (https://www.ebi.ac.uk/jdispatcher/phylogeny/simple_phylogeny). Protein domains were predicted with Interpro Scan on the EMBL-EBI website (https://www.ebi.ac.uk/interpro/search/sequence/).

### Statistics

Statistics were performed using Graphpad Prism 9. Kaplan-Meier plots and Log-Rank (Mantel-Cox) tests were used for survival analyses. In consideration of the observation gaps, a sensitivity test was performed in which deaths on days 7 and 13 were scored on days 4 and 11, respectively, which did not affect the conclusion of the statistical tests. For the logistic regression model, the following parameters were considered as potential predictors for WNV infection status: injection group (PBS, NEGV, AMV1), harvest time-point (d7, d14) and experimental replicate (1,2,3). The parameters ‘injection group NEGV’ and ‘injection group AMV1’ were evaluated first with univariate analysis, followed by step-wise introduction of remaining parameters, including all possible 2-way interaction parameters. Significant parameters (*p* < 0.05) were included in the model if the variance inflation factor was below four. The final model included all parameters, without 2-way interactions. ‘Injection group NEGV’ was a significant negative predictor for WNV infection in univariate analysis (OR = 0.5237, *p* = 0.0012) and in the final model (OR = 0.4704; *p* = 0.0005). ‘Injection group AMV1’ was a non-significant predictor of WNV infection in univariate analysis (OR = 0.6908; *p* = 0.1364) and with the inclusion of harvest time-point and experimental replicate parameters (OR = 0.8046; *p* = 0.4057). The predicted OR for NEGV and the observed overall WNV infection rate in the PBS group was used to obtain an estimate for the effect of NEGV on WNV infection probability.

